# Sugar kinases differentially contribute to vaginal persistence of *Nakaseomyces glabratus* in diabetic mice

**DOI:** 10.64898/2026.12.13.773749

**Authors:** Jolien Vreys, Julie Van Olmen, Eline Schraepen, Odessa Van Goethem, Stefanie Wijnants, Patrick Van Dijck

## Abstract

*Nakaseomyces glabratus* is an important cause of vulvovaginal candidiasis and is isolated more frequently from women with diabetes, yet the fungal factors that promote persistence within the diabetic vaginal environment remain incompletely understood. Adaptation to the nutritional conditions of this niche may contribute to fungal fitness during colonization. In *N. glabratus*, glucose phosphorylation is mediated by the sugar kinases Hxk2, Hxk2b and Glk1, which differ in their biochemical and regulatory properties. Here, we investigated whether sugar kinase function contributes to persistence within the diabetic vaginal niche using a panel of sugar kinase deletion mutants. Complete loss of sugar kinase function impaired growth in host-like media, reduced epithelial-associated fungal recovery and resulted in a pronounced persistence defect in an estrogen-treated, streptozotocin-induced diabetic mouse model. Notably, strains retaining different sugar kinases exhibited distinct persistence phenotypes that were not predicted by residual hexose-phosphorylating capacity or individual *in vitro* fitness traits. While the Hxk2-only strain displayed reduced vaginal persistence despite largely preserved *in vitro* growth, the Glk1-only and Hxk2b-only strains maintained wild-type-comparable vaginal burdens. Furthermore, reduced post-phagocytic proliferation did not consistently correspond to vaginal persistence. Together, these findings demonstrate that sugar kinase function contributes to persistence of *N. glabratus* within the diabetic vaginal environment. The distinct persistence phenotypes of strains retaining different sugar kinases indicate that vaginal persistence cannot be explained solely by hexose-phosphorylating capacity and suggest that kinase-specific biochemical and regulatory properties contribute to fungal fitness within this host niche.

**Author summary:** Women with diabetes are at increased risk of vaginal yeast infections, but the reasons why some fungal species persist in the vaginal environment are not fully understood. One of these fungi, *Nakaseomyces glabratus*, must adapt to the conditions it encounters within the host, including the nutrients available to support growth. Understanding how the fungus survives in this environment may help explain why infections can persist.

We examined the role of three enzymes involved in glucose utilization. Using strains lacking different combinations of these enzymes, we investigated their ability to survive under host-like conditions and to persist in the vagina of diabetic mice. We found that removing all three enzymes strongly reduced persistence. Surprisingly, strains retaining different enzymes behaved differently in the vaginal environment even when laboratory experiments suggested they should perform similarly. This indicates that vaginal persistence cannot be explained simply by the overall ability of the fungus to process glucose.

Our findings suggest that successful colonization of the diabetic vaginal environment depends on specific metabolic adaptations. More broadly, they highlight how differences in nutrient utilization can influence the ability of fungal pathogens to persist within the host.

## Introduction

Vulvovaginal candidiasis (VVC) is one of the most common mucosal fungal infections, with approximately 75% of women experiencing at least one episode during their lifetime [1]. Although *Candida albicans* remains the predominant causative species, *Nakaseomyces glabratus* (formerly *Candida glabrata*) is among the most frequently isolated non-*albicans* species [2–4]. Compared with *C. albicans*, *N. glabratus* exhibits reduced susceptibility to fluconazole, a commonly used antifungal for VVC, which can complicate treatment [5, 6]. Notably, *N. glabratus* is more frequently isolated in certain patient populations, including women with diabetes mellitus [7–10].

In the vagina, *N. glabratus* encounters a complex niche characterized by acidic pH, resident microbiota, hormonal influences, local immune pressures and variable nutrient availability [11–14]. Free glucose concentrations are generally low, whereas glycogen represents an important carbohydrate reservoir. Its abundance is influenced by hormone-dependent accumulation in vaginal epithelial cells, while host- and microbiota-associated processes contribute to its breakdown into metabolizable sugars [15–19]. Lactate and acetate may provide additional carbon sources within the vaginal environment [11, 20]. In addition to these nutritional conditions, *N. glabratus* must interact with the vaginal epithelium to establish and maintain colonization. The ability to acquire and efficiently metabolize available carbon sources may therefore represent an important component of fungal fitness within this host environment.

A key step in the utilization of glucose and other hexoses is their phosphorylation by sugar kinases, enabling their entry into metabolic pathways involved in energy production and biosynthesis [21–25]. Previous work identified three functional hexose-phosphorylating enzymes in *N. glabratus*: Hxk2, Hxk2b and Glk1. Although their functions partially overlap, with deletion of all three genes required to abolish growth when glucose is supplied as the sole carbon source, these enzymes exhibit distinct biochemical and regulatory properties. Hxk2 and Hxk2b display higher phosphorylation capacities, whereas Glk1 is characterized by higher glucose affinity but relatively low maximal phosphorylation capacity. Furthermore, their expression responds differently to sugar availability, with *HXK2* expression favored under sugar-replete conditions, whereas *GLK1* and *HXK2b* show increased expression under sugar limitation [26]. Given the variable nutrient availability within the vaginal environment, these biochemical and regulatory differences may influence the contribution of individual sugar kinases to fungal fitness during colonization. Consistent with this possibility, sugar kinase function has been implicated in host-associated fitness and virulence in other pathogenic fungi, including *C. albicans*, *Cryptococcus neoformans* and *Aspergillus fumigatus* [27–30]. However, whether the distinct biochemical and regulatory characteristics of the *N. glabratus* sugar kinases translate into differential fitness and persistence within the vaginal niche remains unknown.

To address this question, we used a previously characterized panel of sugar kinase deletion strains [26] to assess growth under different nutritional conditions, adhesion and subsequent fungal accumulation on epithelial cell monolayers, and macrophage uptake and intracellular proliferation. Finally, we evaluated the contribution of individual sugar kinase configurations to vaginal colonization using an established estrogen-treated, streptozotocin-induced diabetic mouse model.

## Results

### Sugar kinase requirements for growth depend on nutrient environment

Previous work demonstrated that the triple sugar kinase deletion mutant is unable to grow when glucose is the sole carbon source [26]. Since the vaginal environment contains multiple carbon sources, we examined the growth of the sugar kinase deletion strains in vaginal simulative medium (VSM), which contains glucose alongside several alternative carbon sources, and compared it with growth in RPMI, which contains glucose as the principal carbohydrate. In RPMI, all single and double deletion strains displayed wild-type (WT)-comparable growth profiles, whereas the *hxk2Δ hxk2bΔ glk1Δ* strain showed only minimal growth (**Fig 1A**). A different pattern was observed in VSM (**Fig 1B**). All strains, including the triple deletion mutant, showed comparable increases in OD during the first hours of incubation. At later time points, however, the triple deletion mutant reached a markedly lower final OD than the WT. Consistent with this, area under the growth curve (AUC) analysis revealed a significant reduction in overall growth in VSM for the triple deletion mutant and, to a lesser extent, for the *hxk2Δ glk1Δ* strain (**Fig 1C**). Together, these findings demonstrate that the growth consequences of sugar kinase deletion are highly dependent on nutritional context.

**Fig 1.**
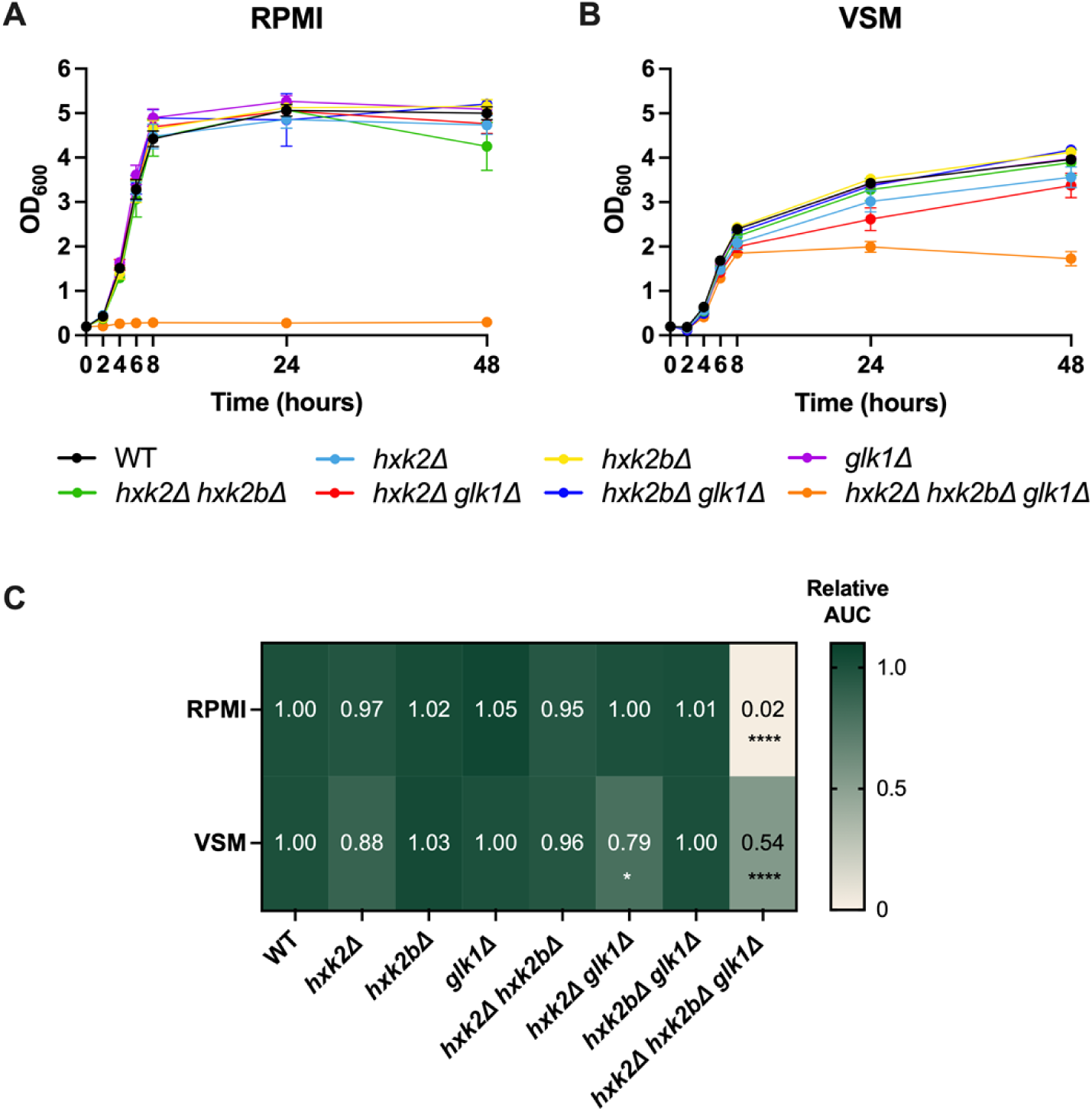
Sugar kinase deletion differentially affects growth in host-like media. Growth of *N. glabratus* sugar kinase deletion strains in **(A)** RPMI and **(B)** vaginal simulative medium (VSM). Growth was monitored by measuring OD₆₀₀ at the indicated time points. Growth curves represent the mean ± SEM of three biological replicates per experiment across three independent experiments. **(C)** Area under the growth curve (AUC) calculated for each strain and normalized to the corresponding WT AUC in each medium. Statistical significance relative to the WT was determined using one-way ANOVA followed by Dunnett’s multiple comparisons test. Significance thresholds: p < 0.05 (*) and p < 0.0001 (***).

### Sugar kinase deletions differentially affect epithelial adhesion and subsequent fungal accumulation

Because adhesion to epithelial cells represents an early step in vaginal colonization [31], we assessed the effect of sugar kinase deletion on adhesion to A-431 epithelial cell monolayers. After 90 minutes, the *hxk2Δ hxk2bΔ glk1Δ* strain showed significantly reduced adhesion compared with the WT, whereas all single and double deletion strains displayed WT-comparable adhesion levels (**Fig 2A**).

**Fig 2.**
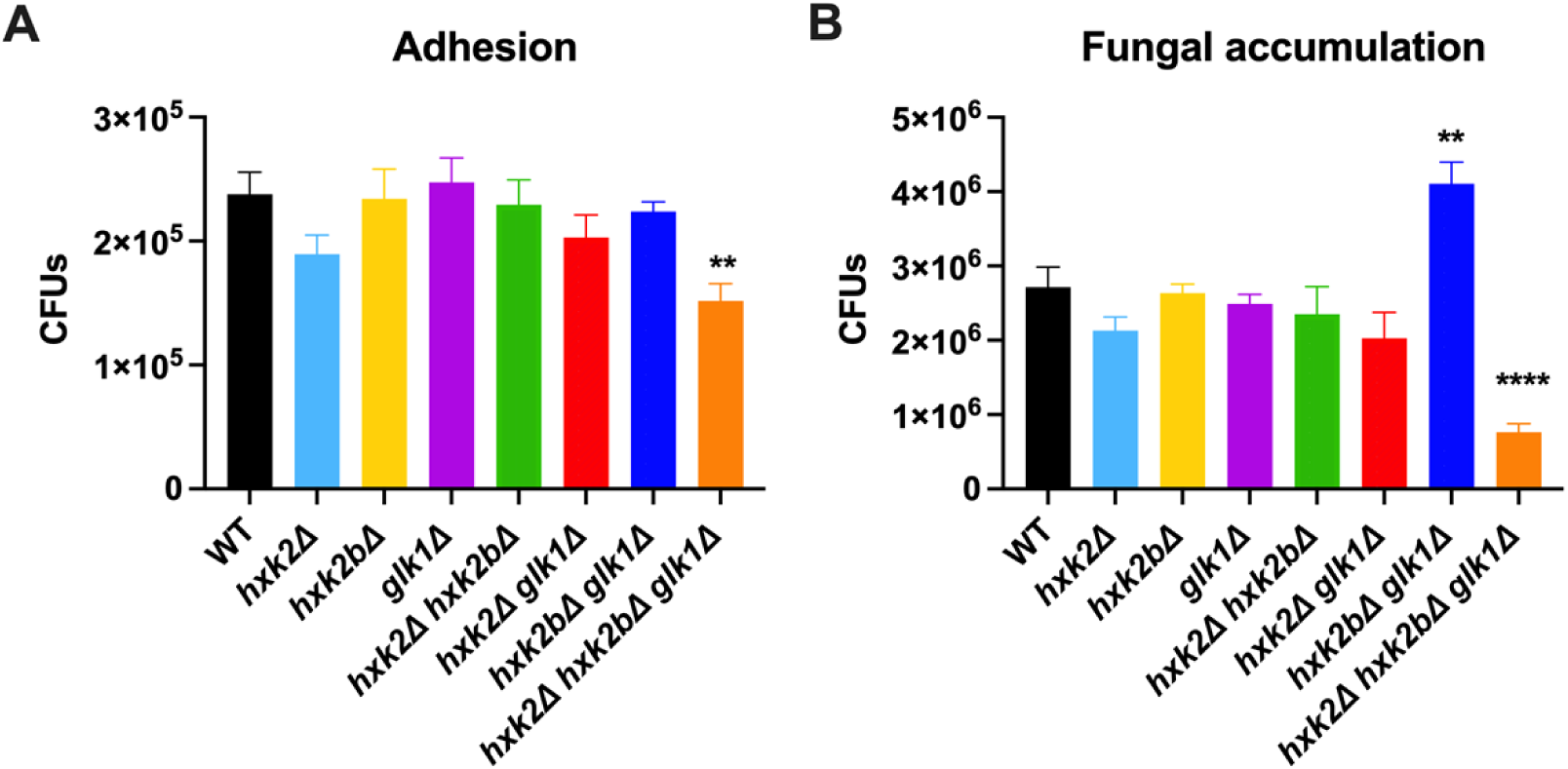
Sugar kinase deletion alters epithelial adhesion and subsequent fungal accumulation. **(A)** A-431 epithelial cell monolayers were inoculated with 2 × 10⁵ fungal cells per well at a multiplicity of infection (MOI) of 10. After 90 min, non-adherent fungal cells were removed by washing. **(A)** Adhesion of *N. glabratus* sugar kinase deletion strains, quantified by colony-forming unit (CFU) enumeration immediately after washing. **(B)** Epithelial-associated fungal recovery following an additional 24 h of incubation in fresh medium, quantified by CFU enumeration. Data are presented as the mean ± SEM of three biological replicates, each with three technical replicates, assessed in at least three independent experiments. Statistical significance relative to the WT was determined using one-way ANOVA followed by Dunnett’s multiple comparisons test. Significance thresholds: p < 0.01 (**) and p < 0.0001 (****).

To determine whether sugar kinase deletion also affected subsequent epithelial-associated fungal accumulation, adherent fungal cells were incubated for an additional 24 hours. The triple deletion mutant showed significantly reduced fungal recovery, whereas the *hxk2bΔ glk1Δ* strain (Hxk2-only) exhibited significantly increased recovery compared with the WT (**Fig 2B**). Notably, the increased accumulation of the Hxk2-only strain was not accompanied by increased initial adhesion, indicating that sugar kinase deletion affected epithelial adhesion and subsequent epithelial-associated fungal accumulation differently.

### Multiple sugar kinase deletions reduce post-phagocytic proliferation without affecting macrophage uptake

*N. glabratus* can survive and proliferate within macrophages, where fungal cells encounter nutrient limitation and host-imposed stresses [32]. As sugar kinase function may influence metabolic pathways involved in biosynthesis and stress protection, we investigated whether sugar kinase deletion affects macrophage uptake and subsequent intracellular proliferation. Uptake efficiency did not differ significantly between the WT and any of the sugar kinase deletion strains (**Fig 3A**).

**Fig 3.**
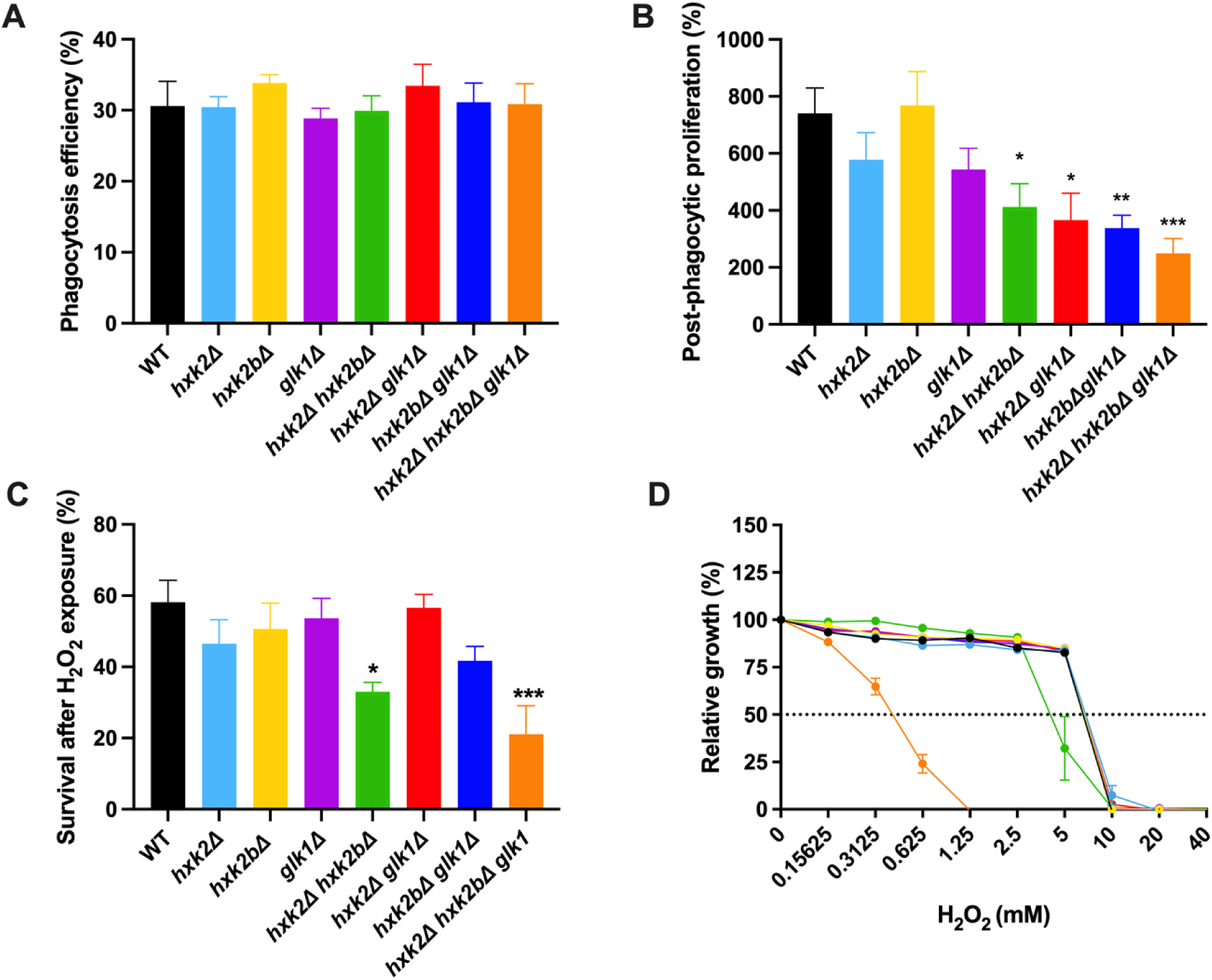
Multiple sugar kinase deletions impair post-phagocytic proliferation and alter oxidative stress susceptibility. For the macrophage assays, bone marrow-derived macrophages (BMDMs) were seeded at 1 × 10⁵ cells per well and infected with 5 × 10⁴ fungal cells per well, corresponding to an MOI of 0.5. **(A)** Phagocytosis efficiency of *N. glabratus* sugar kinase deletion strains after 1 h of incubation with BMDMs, calculated as the percentage of recovered fungal CFUs present in the phagocytosed fraction relative to the total recovered CFUs. **(B)** Post-phagocytic proliferation following an additional 23 h of incubation after removal of non-phagocytosed fungal cells. Proliferation was calculated as the percentage of fungal CFUs recovered after 24 h relative to the estimated number initially phagocytosed. For **(A)** and **(B)**, data represent the mean ± SEM of three biological replicates, each with three technical replicates, assessed in three independent experiments. **(C)** Relative survival following acute exposure to 100 mM H₂O₂ in RPMI at pH 7 for 1 h, calculated as CFUs recovered from treated cultures relative to the corresponding untreated controls. Data represent the mean ± SEM of three biological replicates assessed in two independent experiments. Statistical significance relative to the WT in **(A–C)** was determined using one-way ANOVA followed by Dunnett’s multiple comparisons test. Significance thresholds: p < 0.05 (*), p < 0.01 (**) and p < 0.001 (***). **(D)** Growth of sugar kinase deletion strains following 48 h of exposure to increasing H₂O₂ concentrations in RPMI at pH 4. Relative growth was calculated from background-corrected OD₆₀₀ measurements and expressed relative to the corresponding untreated control. Curves represent the mean ± SEM of three biological replicates, each with two technical replicates, assessed in two independent experiments.

Following phagocytosis, intracellular fungal numbers increased in all strains (**Fig 3B**). However, while the single deletion strains displayed WT-comparable post-phagocytic proliferation, all double deletion strains and the triple deletion mutant showed significantly reduced proliferation compared with the WT. Thus, deletion of multiple sugar kinases reduced the extent of intracellular proliferation without preventing intracellular expansion.

Because macrophage antimicrobial activity involves exposure to reactive oxygen species (ROS) [33], we next examined whether oxidative stress susceptibility corresponded to the reduced post-phagocytic proliferation. Following acute H₂O₂ exposure, reduced survival was observed only in the *hxk2Δ hxk2bΔ* and *hxk2Δ hxk2bΔ glk1Δ* strains (**Fig 3C**). We additionally examined prolonged H₂O₂ exposure at pH 4 to assess survival under combined oxidative and acidic conditions relevant to the macrophage phagolysosomal environment (**Fig 3D**). Under these conditions, the triple deletion mutant showed the greatest growth impairment, whereas a smaller reduction was observed for the Glk1-only strain (*hxk2Δ hxk2bΔ*). In contrast, the Hxk2-only and Hxk2b-only strains did not exhibit increased susceptibility. Thus, H₂O₂ susceptibility did not consistently reflect the reduced post-phagocytic proliferation observed across all double and triple deletion strains.

### Sugar kinase function influences vaginal persistence of *N. glabratus* in diabetic mice

Having characterized the effects of sugar kinase deletion on growth and host-cell interactions *in vitro*, we next investigated whether these deletions influence vaginal persistence in an estrogen-treated, streptozotocin-induced diabetic mouse model. A schematic overview of the experimental procedure is shown in **Fig 4A**. Blood glucose levels were monitored before infection and at euthanasia to confirm the diabetic status of the animals. At day 3 post-infection, the triple deletion mutant (*hxk2Δ hxk2bΔ glk1Δ*) showed a marked reduction in vaginal lavage fungal burden compared with the WT (**Fig 4B**). This reduction was even more pronounced at day 6. The Hxk2-only strain (*hxk2bΔ glk1Δ*) also exhibited significantly reduced vaginal lavage burdens at day 6, although the reduction was less pronounced than that observed for the triple deletion mutant. Notably, no corresponding reduction was observed for the Glk1-only or Hxk2b-only strains.

**Fig 4.**
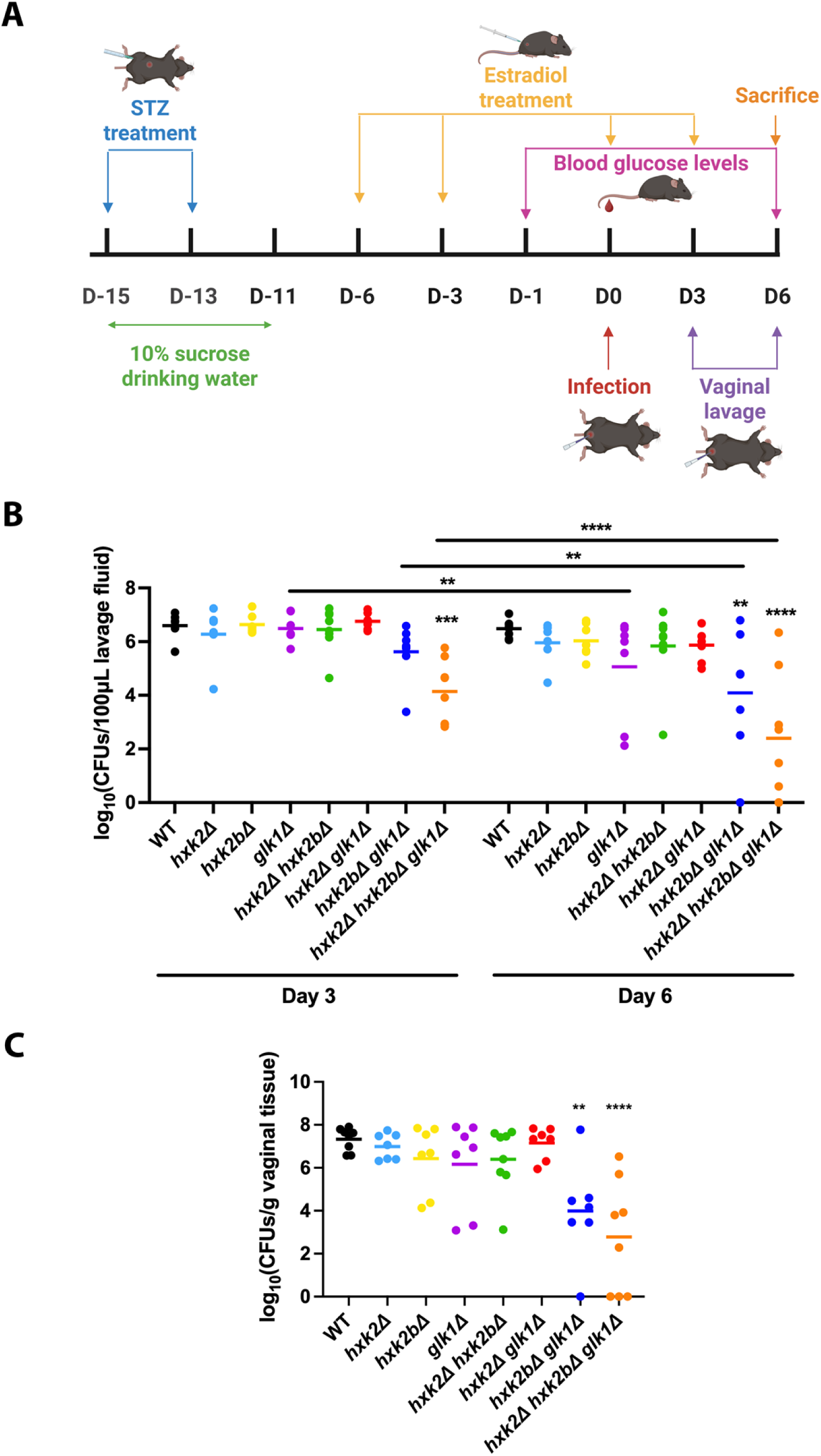
Sugar kinase function contributes to vaginal persistence of *N. glabratus* in diabetic mice. (A) Schematic overview of the diabetic mouse model, indicating streptozotocin (STZ) and β-estradiol administration, blood glucose measurements, intravaginal fungal inoculation, vaginal lavage collection and euthanasia. Created with BioRender.com. **(B)** Vaginal fungal burdens at day 3 and day 6 post-infection, expressed as log₁₀ CFU per 100 µL vaginal lavage fluid. Differences between each deletion strain and the WT at each time point, as well as differences between days 3 and 6 within each strain, were assessed on log₁₀-transformed data using two-way ANOVA followed by Šídák’s multiple comparisons test. **(C)** Vaginal tissue fungal burden at day 6 post-infection, expressed as log₁₀ CFUs per g vaginal tissue. Statistical significance relative to the WT was determined using one-way ANOVA followed by Dunnett’s multiple comparisons test. Individual dots represent individual mice, and horizontal lines indicate the group means. Only mice meeting the predefined diabetes inclusion criterion and remaining in the experiment until day 6 were included in the analyses. Group sizes were n = 8 for WT, *hxk2Δ hxk2bΔ* and *hxk2Δ hxk2bΔ glk1Δ*, and n = 7 for *hxk2Δ*, *hxk2bΔ*, *glk1Δ*, *hxk2Δ glk1Δ* and *hxk2bΔ glk1Δ*. Significance thresholds: p < 0.05 (*), p < 0.01 (**), p < 0.001 (***) and p < 0.0001 (****).

Analysis of vaginal tissue at day 6 revealed a similar pattern, with significantly reduced fungal burdens in the triple deletion mutant and the Hxk2-only strain, whereas the remaining deletion strains showed WT-comparable burdens (**Fig 4C**). Together, these findings indicate that vaginal persistence depends not only on the presence of sugar kinase activity but also on the identity of the retained kinase, as strains retaining only Glk1 or Hxk2b persisted at WT levels whereas the Hxk2-only strain displayed reduced persistence.

To assess epithelial damage, lactate dehydrogenase (LDH) levels were measured in vaginal lavage samples. LDH levels in infected mice were comparable to those in mock-inoculated controls, indicating no detectable increase in epithelial damage under the conditions tested (**Fig S1**). This is consistent with previous observations of limited epithelial damage during *N. glabratus* vaginal colonization in diabetic mice [34].

## Discussion

This study demonstrates that sugar kinase function contributes to vaginal persistence of *N. glabratus* in diabetic mice. Complete loss of hexose phosphorylation resulted in a pronounced persistence defect, with reduced vaginal fungal burdens at both days 3 and 6. The Hxk2-only strain showed a more limited defect, with reduced vaginal burdens detected only at day 6. In contrast, the Glk1-only and Hxk2b-only strains showed no detectable reduction in vaginal burden compared with the WT. The contrasting outcomes of the Hxk2-only and Glk1-only strains suggest that vaginal fitness may depend on kinase-specific properties beyond maximal hexose-phosphorylating capacity alone. Furthermore, these *in vivo* differences were not consistently reflected by individual *in vitro* phenotypes, particularly epithelial-associated fungal accumulation and post-phagocytic proliferation.

Diabetes is a recognized risk factor for VVC [10, 35, 36] and sustained vaginal colonization by *N. glabratus* in mice has been shown to require both diabetes and estrogen treatment [34, 37]. Because vaginal persistence was assessed in diabetic mice, an important question is whether the reduced burdens of sugar kinase-deficient strains reflect impaired growth in a glucose-enriched niche or a broader limitation in adaptation to the vaginal environment. However, vaginal glucose concentrations are generally low and variable, and diabetes does not necessarily result in elevated glucose concentrations in vaginal fluid [16, 34, 35, 38, 39]. Moreover, glucose supplementation of the inoculum was insufficient to establish sustained *N. glabratus* colonization in non-diabetic mice [34]. Similarly, increased persistence in a diabetic *Streptococcus agalactiae* vaginal colonization model was associated with altered mucosal cytokine responses rather than increased reproductive tract glucose concentrations [38]. These observations suggest that diabetes may influence vaginal colonization through alterations in mucosal immune responses and other host-associated factors, rather than increased luminal glucose availability alone. Consequently, the reduced persistence of the triple deletion strain cannot readily be attributed to an inability to exploit elevated vaginal glucose. Nevertheless, the contribution of local glucose availability remains uncertain, as vaginal glucose concentrations were not measured in this study. Lavage-based measurements would be affected by variable dilution due to differences in vaginal fluid volume and may not accurately capture spatial and temporal variations in glucose availability.

Despite its inability to grow when glucose is supplied as the sole carbon source [26], the triple deletion mutant showed limited growth in RPMI and substantial early growth in VSM, both of which contain glucose. Previous work had already demonstrated that this strain could grow on glycerol [26], but the present findings show that glucose does not prevent its growth in more complex nutritional environments. Growth under these conditions may be supported by alternative nutrients or non-hexose carbon sources that can enter central metabolism without requiring phosphorylation by these sugar kinases. This indicates that the contribution of sugar kinase activity to growth depends strongly on the surrounding nutritional environment. Nutritional context also affected the compensatory capacity of the individual kinases, as the Hxk2b-only strain (*hxk2Δ glk1Δ*) showed mildly reduced overall growth in VSM despite the strong compensatory capacity of Hxk2b demonstrated previously [26].

However, these growth phenotypes did not consistently predict vaginal persistence. The Hxk2-only strain showed reduced persistence even though its growth was comparable to that of the WT, whereas the Hxk2b-only strain maintained WT-comparable vaginal burdens despite mildly reduced growth in VSM. Similarly, the Glk1-only strain maintained WT-comparable vaginal burdens, although Glk1 has a relatively low maximal phosphorylation capacity [26]. In the vaginal environment, where nutrient availability may be limited and variable, the ability to utilize available substrates efficiently could be more relevant than maximal phosphorylation capacity under laboratory conditions. The distinct kinetic and regulatory properties of the individual kinases offer a possible explanation for the observed differences. The high glucose affinity of Glk1 may be advantageous under conditions of low or fluctuating glucose availability, whereas the lower glucose affinity of Hxk2 and its preferential expression under sugar-replete conditions [26] may limit its effectiveness in such an environment. Thus, the contrasting outcomes of the Glk1-only and Hxk2-only strains suggest that kinase-specific properties may influence vaginal persistence beyond maximal hexose-phosphorylating capacity alone. Whether these properties account for the observed differences in persistence remains to be established.

Beyond growth, epithelial-associated fungal accumulation also did not consistently reflect vaginal persistence. The Hxk2-only strain showed increased epithelial-associated fungal accumulation after 24 hours despite WT-comparable initial adhesion and reduced vaginal persistence. Thus, enhanced epithelial-associated accumulation under static *in vitro* conditions did not translate into improved vaginal persistence *in vivo*. This discrepancy may partly reflect differences between the epithelial model and the vaginal environment. The assays were performed on epithelial cell monolayers in RPMI, which does not reproduce the nutritional and physicochemical conditions of the vaginal environment. Because adhesin expression in *N. glabratus* is influenced by environmental conditions [40–42], the adhesins expressed under the assay conditions may differ from those expressed within the vaginal niche. Furthermore, fungal recovery after 24 hours does not distinguish proliferation from differences in aggregation, retention or detachment. The distinction between epithelial-associated accumulation and vaginal biofilm formation is also important: mature *N. glabratus* biofilms were not detected in a previous murine vaginal model [34], whereas epithelial-associated fungal communities, including structures containing extracellular material, have been observed in biopsies from women with recurrent VVC [43].

In contrast, the triple deletion mutant showed reduced initial adhesion and subsequent epithelial-associated fungal recovery. However, its markedly impaired growth in RPMI and lower initial adhesion complicate interpretation of the reduced recovery after 24 hours. Changes in adhesin expression or surface presentation could also contribute to the initial adhesion defect. Similarly, loss of hexose phosphorylation in *C. albicans* has been associated with reduced adhesion and altered expression of adhesion-related genes [27]. Although impaired epithelial interactions may contribute to the reduced vaginal persistence of the triple deletion mutant, a direct causal relationship remains to be established.

In addition to nutritional conditions and epithelial interactions, host immune defenses may influence fungal persistence within the vaginal environment. Although *N. glabratus* colonization is associated with a comparatively limited inflammatory response [34, 35, 44, 45], the fungus can survive and proliferate within macrophages, where adaptation to nutrient limitation and antimicrobial stresses is required [46]. While macrophage uptake remained WT-comparable, all double deletion strains and the triple deletion mutant showed reduced post-phagocytic proliferation despite retaining the ability to expand intracellularly. Intracellular growth requires extensive metabolic reprogramming in *N. glabratus*, including activation of alternative carbon metabolism followed by later induction of glycolytic genes [47]. The reduced proliferation of strains retaining only one or no functional sugar kinases may therefore reflect limitations in metabolic adaptation to the intracellular environment.

Stress adaptation may represent an additional constraint on intracellular fitness, although H₂O₂ susceptibility did not consistently correspond to the reduced post-phagocytic proliferation observed across the deletion panel. This may reflect the complexity of the macrophage environment, where multiple metabolic and antimicrobial stresses act simultaneously [48]. Indeed, previous work demonstrated that *N. glabratus* can be more susceptible to combinations of environmental stresses than to individual stresses [49]. Furthermore, altered hexose phosphorylation could affect fungal cell wall organization or the exposure of immunostimulatory components, potentially influencing macrophage ROS production, as observed for other *N. glabratus* mutants with altered cell wall properties [50]. Importantly, reduced post-phagocytic proliferation did not consistently correspond to reduced vaginal persistence, as all double deletion strains exhibited reduced intracellular proliferation, whereas only the Hxk2-only strain showed a significant persistence defect *in vivo*. The lack of correspondence between these phenotypes suggests that macrophage fitness is unlikely to be the primary driver of the vaginal colonization outcomes observed in this study. Rather, these findings indicate that intracellular fitness alone is insufficient to explain the differential persistence phenotypes and that additional niche-specific fitness determinants must contribute to successful colonization.

Together, these findings demonstrate that sugar kinase function contributes to vaginal persistence of *N. glabratus* in diabetic mice, but that the observed phenotypes cannot be predicted from growth, epithelial-associated fungal accumulation or post-phagocytic proliferation alone. The contrasting outcomes of the Glk1-only and Hxk2-only strains further suggest that maximal hexose-phosphorylating capacity alone is insufficient to explain vaginal fitness. More broadly, our findings suggest that successful adaptation to host-associated niches may depend not only on the capacity to utilize available nutrients but also on the specific biochemical and regulatory properties of the enzymes involved. The differential persistence of the sugar kinase mutants highlights metabolic specialization as a potential determinant of fungal fitness and provides a framework for investigating how nutrient utilization pathways contribute to persistence within host environments.

## Materials and methods

### *N. glabratus* strains and culture conditions

The *N. glabratus* WT strain ATCC 2001 and the derived sugar kinase deletion mutants used in this study are listed in **Table 1**. Three independently constructed deletion strains per genotype were included in the *in vitro* experiments. Fungal strains were cultured at 37°C in YPG medium containing 1% (w/v) yeast extract (Merck), 2% (w/v) bacteriological peptone (Oxoid) and 3% (v/v) glycerol; RPMI medium containing 1.04% (w/v) RPMI-1640 powder with L-glutamine and without sodium bicarbonate (Sigma-Aldrich) and 3.453% (w/v) 3-(N-morpholino)propane sulfonic acid (MOPS; Sigma-Aldrich), adjusted to pH 4 or 7 as required; or VSM prepared as described previously [51].

**Table 1.** ***Nakaseomyces glabratus* strains used in this study.**

| **Strain** | **Relevant phenotype** | **Reference** |
|---|---|---|
| ATCC2001 | WT | [52] |
| *hxk2Δ* | *hxk2Δ::FRT* | [26] |
| *hxk2bΔ* | *hxk2bΔ::FRT* | [26] |
| *glk1Δ* | *glk1Δ::FRT* | [26] |
| *hxk2Δ hxk2bΔ* | *hxk2Δ::FRT hxk2bΔ::FRT* | [26] |
| *hxk2Δ glk1Δ* | *hxk2Δ::FRT glk1Δ::FRT* | [26] |
| *hxk2bΔ glk1Δ* | *hxk2bΔ::FRT glk1Δ::FRT* | [26] |
| *hxk2Δ hxk2bΔ glk1Δ* | *hxk2Δ::FRT hxk2bΔ::FRT glk1Δ::FRT* | [26] |

### Growth in host-like media

Fungal cells were grown overnight in YPG, washed twice with phosphate-buffered saline (PBS) and diluted to an OD₆₀₀ of 0.2 in RPMI at pH 7 or VSM. Cultures were incubated in glass tubes at 37°C with shaking, and OD₆₀₀ was measured after 2, 4, 6, 8, 24 and 48 h. Overall growth was assessed by calculating the AUC, with values normalized to the corresponding WT in each medium. Three biological replicates were assessed in three independent experiments.

### Epithelial adhesion and subsequent fungal accumulation

A-431 human vaginal epithelial cells were cultured in RPMI-1640 (Gibco) supplemented with 10% heat-inactivated fetal calf serum (FCS; Gibco) and 100 U/mL penicillin-streptomycin (Gibco) at 37°C and 5% CO₂. Epithelial cells were seeded in 96-well plates at 2 × 10⁴ cells per well and incubated for 3 days. Fungal cells were grown overnight in YPG, washed twice with PBS, counted using a Bürker counting chamber and added at 2 × 10⁵ cells per well, corresponding to a MOI of 10. After 90 min at 37°C and 5% CO₂, non-adherent fungal cells were removed by washing. For the adhesion assay, epithelial cells were treated with 0.5% trypsin-EDTA (Gibco) for 10 min, neutralized with FCS-containing medium, scraped and sonicated. Samples were serially diluted and plated on YPG agar for CFU enumeration. For epithelial-associated fungal accumulation assays, fresh medium was added to the washed wells, followed by an additional 24 h of incubation. Epithelial-associated fungal cells were then recovered by washing, trypsinization, scraping and sonication, followed by serial dilution and CFU enumeration on YPG agar. Three biological replicates, each with three technical replicates, were assessed in at least three independent experiments.

### Bone marrow-derived macrophages

Primary BMDMs were generated as described previously [27], with minor modifications. Bone marrow isolated from the femurs and tibias of 12-week-old female C57BL/6J mice (Charles River Laboratories) was differentiated for 10 days at 37°C and 5% CO₂ in IMDM (Gibco) supplemented with 10% heat-inactivated FCS (Gibco), 100 U/mL penicillin-streptomycin (Gibco) and 30% L-cell-conditioned medium. One day before infection, BMDMs were seeded in Nunc F96 MicroWell plates at 1 × 10⁵ cells per well.

To assess phagocytosis efficiency, fungal cells were grown overnight in YPG, washed twice with PBS and added to BMDMs at 5 × 10⁴ cells per well, corresponding to a MOI of 0.5. Plates were incubated on ice for 20 min to synchronize phagocytosis, followed by incubation for 1 h at 37°C and 5% CO₂. Non-phagocytosed fungal cells were collected from the culture medium and wash fractions. BMDMs were then lysed with Triton X-100 (1% final concentration in PBS) and scraped to recover phagocytosed fungal cells. Both fractions were sonicated, serially diluted and plated on YPG agar for CFU enumeration. Phagocytosis efficiency was calculated as the percentage of recovered fungal CFU that were phagocytosed, relative to the total CFU recovered from the phagocytosed and non-phagocytosed fractions. Three biological replicates, each with three technical replicates, were assessed in three independent experiments.

To assess post-phagocytic proliferation, fungal cells were prepared and added to BMDMs as described above. Following synchronized phagocytosis and incubation for 1 h, non-phagocytosed fungal cells were removed, and fresh differentiation medium was added. BMDMs were incubated for an additional 23 h at 37°C and 5% CO₂, after which they were lysed with Triton X-100 (1% final concentration in PBS) and scraped. Non-phagocytosed fungal cells collected after 1 h and intracellular fungal cells recovered after 24 h were sonicated, serially diluted and plated on YPG agar for CFU enumeration. Post-phagocytic proliferation was calculated as the percentage of fungal CFU recovered after 24 h relative to the estimated number of initially phagocytosed cells, determined by subtracting non-phagocytosed CFU after 1 h from the input CFU. Three biological replicates, each with three technical replicates, were assessed in three independent experiments.

### Acute H_2_O_2_ survival

Fungal cells were grown overnight in YPG, washed twice with PBS and adjusted to an OD₆₀₀ of 0.2 in RPMI at pH 7. After 5 h of incubation at 37°C, cultures were divided into untreated controls and samples exposed to 100 mM H₂O₂ for 1 h. Cells were serially diluted and plated in duplicate on YPG agar for CFU enumeration. Relative survival was calculated as the ratio of CFUs recovered after H₂O₂ exposure to those recovered from the corresponding untreated control. Three biological replicates were assessed in two independent experiments.

### Prolonged H₂O₂ exposure at acidic pH

Fungal cells were grown overnight in YPG, washed twice with PBS and diluted to an OD₆₀₀ of 0.001 in 200 µL RPMI at pH 4 containing a twofold serial dilution of H₂O₂ (0.15625-40 mM; Sigma-Aldrich). Assays were performed in round-bottom 96-well plates. Wells without H₂O₂ served as growth controls, while wells without fungal cells were used for background correction. Following incubation for 48 h at 37°C, OD₆₀₀ was measured using a Synergy H1 microplate reader (BioTek). Relative growth was calculated as the percentage of growth in the presence of H₂O₂ compared with the corresponding untreated control, using background-corrected OD₆₀₀ values. Three biological replicates, each with two technical replicates, were assessed in two independent experiments.

### Vaginal infection mouse model

The diabetic mouse model was adapted from Nash et al. [34], with minor modifications. Eight-week-old female C57BL/6J mice (Janvier Labs) were housed at 22-24°C and 45-70% relative humidity under a 12-h light/dark cycle. Diabetes was induced by two intraperitoneal injections of freshly prepared streptozotocin (150 mg/kg; Sigma-Aldrich) dissolved in 50 mM citrate buffer (pH 4.5), administered 15 and 13 days before infection following a 4-h fast. To prevent hypoglycemia, drinking water was supplemented with 10% sucrose from the first injection until 48 h after the second injection. Blood glucose levels were measured from tail blood one day before infection and at euthanasia. Only mice with blood glucose concentrations exceeding 200 mg/dL at both time points were included in the analysis. Pseudo-oestrus was induced by subcutaneous injection of 0.2 mg β-estradiol 17-valerate (Sigma-Aldrich) in 100 µL sesame oil (Sigma-Aldrich) every 3 days, beginning 6 days before infection and continuing throughout the experiment.

Fungal cells were grown overnight in YPG and washed twice with PBS. Mice were inoculated intravaginally with 10 µL PBS containing 1 × 10⁹ fungal cells/mL or mock-inoculated with 10 µL PBS. Following inoculation, mice were maintained in a supine position with the hindquarters elevated for 10 min. Vaginal lavage samples were collected at days 3 and 6 post-infection using two consecutive washes with 50 µL PBS. Lavage samples were centrifuged at 1,200 rpm for 10 min, and the pellets were resuspended in PBS, serially diluted and plated on CHROMagar CFU enumeration. At day 6 post-infection, mice were euthanized, and vaginal tissues were collected, homogenized, serially diluted and plated on CHROMagar for CFU enumeration. Mice reaching humane endpoints before the scheduled endpoint were euthanized and excluded from the analysis.

Epithelial damage was assessed by measuring LDH activity in vaginal lavage supernatants. Samples were diluted 1:5 in PBS and analyzed using the CyQUANT LDH Cytotoxicity Assay Kit (Invitrogen) according to the manufacturer’s instructions.

### Ethical approval

All animal experiments were approved by the KU Leuven Ethical Committee for Animal Experimentation and conducted in accordance with applicable institutional and governmental regulations under project numbers Bio-195/2024 and 082/2024.

### Statistics

Statistical analyses were performed using GraphPad Prism version 10. Unless otherwise indicated, data are presented as mean ± SEM. Statistical tests are specified in the corresponding figure legends.

## Availability of data

All original data are available upon request.

## Authors’ contributions

**J.V.**: Conceptualization, Methodology, Investigation, Data-analysis, Visualization, Writing – Original Draft, Writing – review & editing. **J.V.O.**: Investigation, Data-analysis. **E.S.**: Investigation, Data-analysis. **O.V.G.**: Investigation. **S.W.**: Conceptualization, Writing – review & editing, Supervision. **P.V.D.**: Conceptualization, Writing – review & editing, Supervision.

